# Sterically Accommodated Asynchronous Co-Translocation Enables Massively Parallel Nanopore Sensing of Single-Molecule Interactions

**DOI:** 10.64898/2026.12.05.771024

**Authors:** Yishuo Zhang, Hailin Pan, Yunfeng Zhang, Huixian Zeng, Beibei He, Shizhe Jiang, Lingxuan Zhang, Wenzhi Wang, Habib Muhammad, Liuxin Shi, Xiao Shi, Dapeng Wang, Tianyu Xue, Xue Wu, Wenfeng Liu, Ou Wang, Chuanyu Liu, Yuliang Dong, Longqi Liu, Junyi Chen, Xun Xu, Ji Wang

## Abstract

Nanopore single-molecule sensing provides ultrasensitive analysis of biomolecular interactions. However, current paradigms rely on direct physical occlusion of the pore by the binding complex, necessitating bespoke pore engineering that severely limits assay universality and multiplexing. Here, we report a nanoscale sensing architecture, termed sterically accommodated asynchronous co-translocation (SAAC), that fundamentally alters this signal transduction mechanism. By laterally tethering a ligand to a DNA backbone via a flexible linker, target binding induces steric arrest at the nanopore entrance, mechanically stalling a downstream reporter molecule within the sensing region to generate a universal, ligand-target-independent readout. We demonstrate the versatility of SAAC across equilibrium binding measurements, N-terminal single amino acid recognition, small-molecule drug engagement, and multiplexed linear epitope mapping. Furthermore, integrating this platform with AI-driven sequence prediction and cDNA display enables an end-to-end screening framework to discover and kinetically characterize *de novo* designed peptide binders for the MDM2 oncoprotein. This strategy effectively repurposes scalable nanopore arrays into versatile quantitative biosensors for high-throughput interactome profiling.

## Introduction

Nanopore-based single-molecule sensing has emerged as an ultrasensitive platform for the analysis of biomolecular interactions at the nanoscale^1,2^. Building on its broad adoption in protein profiling and diagnostics, quantifying dynamic ligand-target interactions represents a prominent frontier essential for elucidating complex biological processes^3,4^. Mechanistically, current strategies rely on direct physical interactions between the binding complex and the nanopore^5–14^. For example, fusion and display strategies using OmpG porins present peptide motifs or antigens at the pore entrance, reporting interactions through open-pore current perturbations upon protein binding^6–8^. Alternatively, strategies exploiting the intrinsic spatial confinement of nanopores such as *α*-HL, YaxAB, and MspA arrest the binding complex within or at the pore lumen, producing characteristic current signatures^11–14^. This inherent induction mechanism, via pore occlusion or lumen occupation, dictates that each interaction pair must be matched to a specific nanopore system, necessitating bespoke engineering for every new binding complex and severely limiting assay universality and multiplexed throughput^9,11^. Overcoming this barrier necessitates a conceptual departure from this direct-induction approach, fundamentally altering the physical mechanism by which single-molecule binding events are transduced into current perturbations.

Here, we report a strategy termed sterically accommodated asynchronous co-translocation (SAAC) that achieves this conceptual leap. In this architecture, the ligand molecule is laterally tethered to a DNA backbone via a flexible linker. Upon target binding, steric arrest of the complex at the pore entrance mechanically stalls the downstream reporter molecule within the nanopore sensing region. By generating readouts through this ligand-target-independent reporter rather than the binding complex itself, SAAC establishes a universal sensing interface. We demonstrate the versatility of this mechanism across diverse applications, including equilibrium binding measurements, peptide N-terminal amino acid recognition, small-molecule drug engagement, and multiplexed linear epitope mapping. Furthermore, by coupling this approach with AI-driven sequence prediction^15^ and cDNA display^16^, we establish an end-to-end screening framework for the discovery and kinetic characterization of *de novo* designed peptide binders targeting proteins of interest, effectively repurposing highly scalable nanopore arrays into versatile quantitative biosensors for comprehensive interactome profiling.

## Results

### Single-Molecule Interactions Profiling via SAAC

To experimentally realize the flexible-linker-mediated SAAC, we engineered a DNA–peptide construct designed to translate binding events into distinct current inversions. Specifically, a flexible PEG linker tethers the peptide to the DNA backbone, with a consecutive abasic (AP) reporter region positioned immediately downstream of the conjugation site. Ligated to a helicase-bound adapter, this library is sequenced on a high-throughput nanopore array (**Fig. 1a**, left). Driven by differential translocation dynamics, the unbound conjugate generates a pronounced AP site-induced current plateau at the reporter region. Conversely, specific protein binding to the peptide inverts this signal from a peak to a deep downward blockade (**Fig. 1a**, right), providing a visually intuitive readout of the single-molecule interaction state.

**Figure 1.**
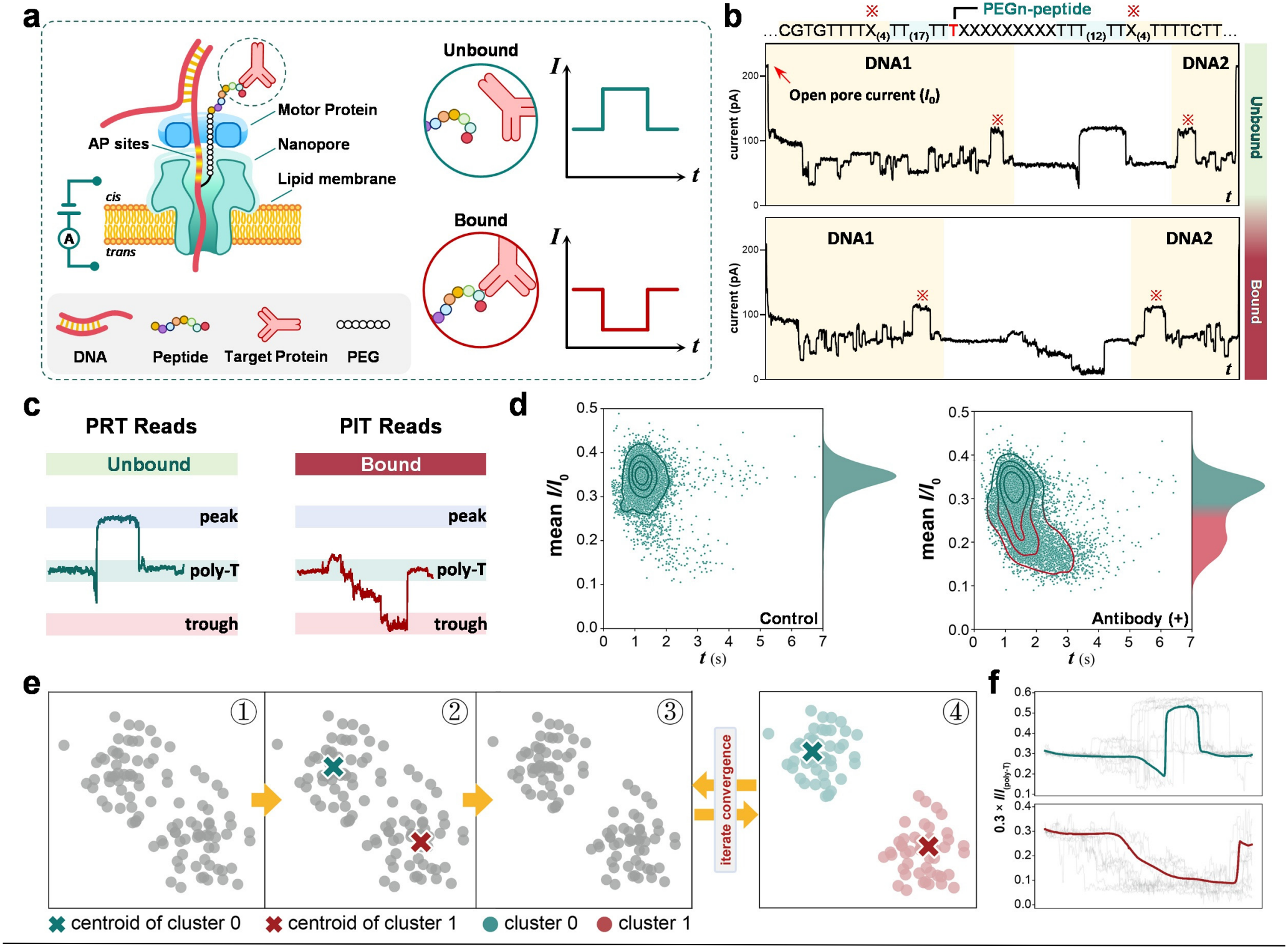
Nanopore-based readout of peptide–protein interaction. **a**, Schematic of the assay setup based on SAAC. An insulating membrane containing a single nanopore separates the *cis* and *trans* chambers. A DNA molecule, threaded by a motor protein to control translocation speed, is captured by the nanopore under a positive potential applied to the *trans* chamber. A target peptide is conjugated to an internal site on the DNA strand via a PEG linker, adjacent to downstream consecutive abasic (AP) sites. In the presence of the target protein in the *cis* chamber, two distinct signal signatures are observed: the unbound state yields a current peak, whereas the protein-bound state inverts this signal into a current trough. (Image: bioxtool.com) **b**, Partial key sequence design of the Oligo-PEGlinker-Peptide (OPLP) library and representative sensing traces. The DNA template contains upstream (DNA1) and downstream (DNA2) regions (light yellow backgrounds) flanked by four AP sites (X_4_, red stars) serving as positional markers. The central reporter region features nine AP sites (X_9_) flanked by poly-T sequences (light green background), with the peptide conjugated to a DBCO-modified thymine (bold red) via a PEG linker. (Top) A representative unbound trace from the FLAG-tag peptide related OPLP library. The X_4_ marker peaks (red stars, ∼110 pA) facilitate the extraction of the central poly-AP/poly-T window, defined as PEG-induced rapid translocation reads (PRT). (Bottom) A corresponding bound trace following anti-FLAG antibody addition. Protein binding inverts the poly-AP peak into a deep trough, defining PEG-induced transition reads (PIT). **c**, Typical extracted trace windows of PRT reads (left) and PIT reads (right) representing unbound/bound states. Shading highlights the poly-AP current peak (light blue), the steady current induced by poly-T (light green), and the protein-bound, inverted poly-AP current trough (red). **d**, Scatter plot with density contours and marginal distributions of mean *I*/*I*_*0*_ versus dwell time (*t*). (Left) Control reads without antibody. (Right) Upon antibody addition, a distinct subpopulation of PIT reads emerges (red contours), creating an additional accumulation peak at a lower *I*/*I*_*0*_ value (shaded red). **e**, Schematic of iterative soft dynamic time warping (soft-DTW) *k*-means clustering for classifying PRT and PIT reads into two clusters. ①: Reads distribution; ②: Initialize cluster centroids; ③: Refine distribution via distance to centroids; ④: Refine cluster centroids with soft-DTW barycenters. **f**, Representative clustered signals of automatically classified PRT (top) and PIT (bottom) reads. The thick green and red traces represent the respective cluster barycenters, overlaid on individual extracted reads (light gray).

To validate this morphological sensing mechanism, we applied the strategy to a well-characterized model system using the FLAG-tag peptide and an anti-FLAG antibody on our previously established nanopore sensing platform^17,18^. The DNA template comprised upstream and downstream flanking segments (DNA1 and DNA2) punctuated by four consecutive AP sites (X_4_) to serve as distinct positional markers, whereas the central reporter region featured nine consecutive AP sites (X_9_) flanked by poly-T sequences. Crucially, the FLAG-tag peptide was tethered via a PEG linker to a DBCO-modified thymine positioned immediately preceding the X_9_ region (**Fig. 1b**). We constructed the corresponding Oligo-PEGlinker-Peptide (OPLP) library and acquired single-molecule sequencing traces under standard conditions (0.5 M KCl, 10 mM HEPES, 0.5 mM ATP, 1 mM MgCl_2_, pH 8.0, 25 °C, 180 mV bias, 5 kHz sampling). As shown in **Figure 1b**, in the absence of anti-FLAG antibody in the *cis* chamber, exclusively unbound reads were observed. Flanked by the current peaks (red stars, ∼110 pA) generated by the two X_4_ markers, the central region exhibited a transient downward current spike followed immediately by an upward current peak generated by the X_9_ reporter above the poly-T baseline (**Fig. 1b**, top). By contrast, upon the addition of the anti-FLAG antibody, a distinct class of bound reads emerged, altering the trace morphology dramatically: whereas the DNA1/2 and poly-T baseline signals remained constant, specific peptide-protein binding inverted the X_9_ peak into a deep current trough (**Fig. 1b**, bottom). Because this pronounced signal transition occurred exclusively within the predefined reporter window, the trace topology directly and visually dictated the molecular interaction status.

While the two binding states exhibit visually distinct signal topologies, the massive data volume generated by high-throughput arrays necessitates an automated classification pipeline. We first algorithmically extracted the reporter windows using the consistent X_4_ marker peaks. Reads exhibiting the upward AP-site peak were classified as PEG-induced Rapid Translocation (PRT) reads (unbound), whereas reads with the deep blockade were classified as PEG-induced Transition (PIT) reads (bound) (**Fig. 1c**, see **Fig. 2** for detailed discussion). When analyzing these events using conventional scatter plots of mean *I/I*_*0*_ (the ratio of blockade current to open pore current) versus ***t*** (dwell time), it is evident that upon antibody addition, a distinct PIT population emerges, characterized by longer dwell times and lower blockade currents (**Fig. 1d**). However, the boundary between this bound population and the unbound PRT control is not sufficiently clear; simple empirical thresholds are therefore insufficient for reliable discrimination (**Fig. 1d**). Recognizing their distinct morphological differences, we developed a classification pipeline based on raw signal morphology. We applied an iterative soft dynamic time warping (soft-DTW) *k*-means algorithm to cluster the time-series data by shape, continuously refining the cluster assignments and centroids (**Fig. 1e**). The resulting soft DTW barycenters reveal a stark divergence between the two populations (**Fig. 1f**). This confirms that our library design amplifies signal differences sufficiently to reduce complex event identification to straightforward morphological sorting, establishing a robust and automated framework for resolving single molecule binding states.

**Figure 2.**
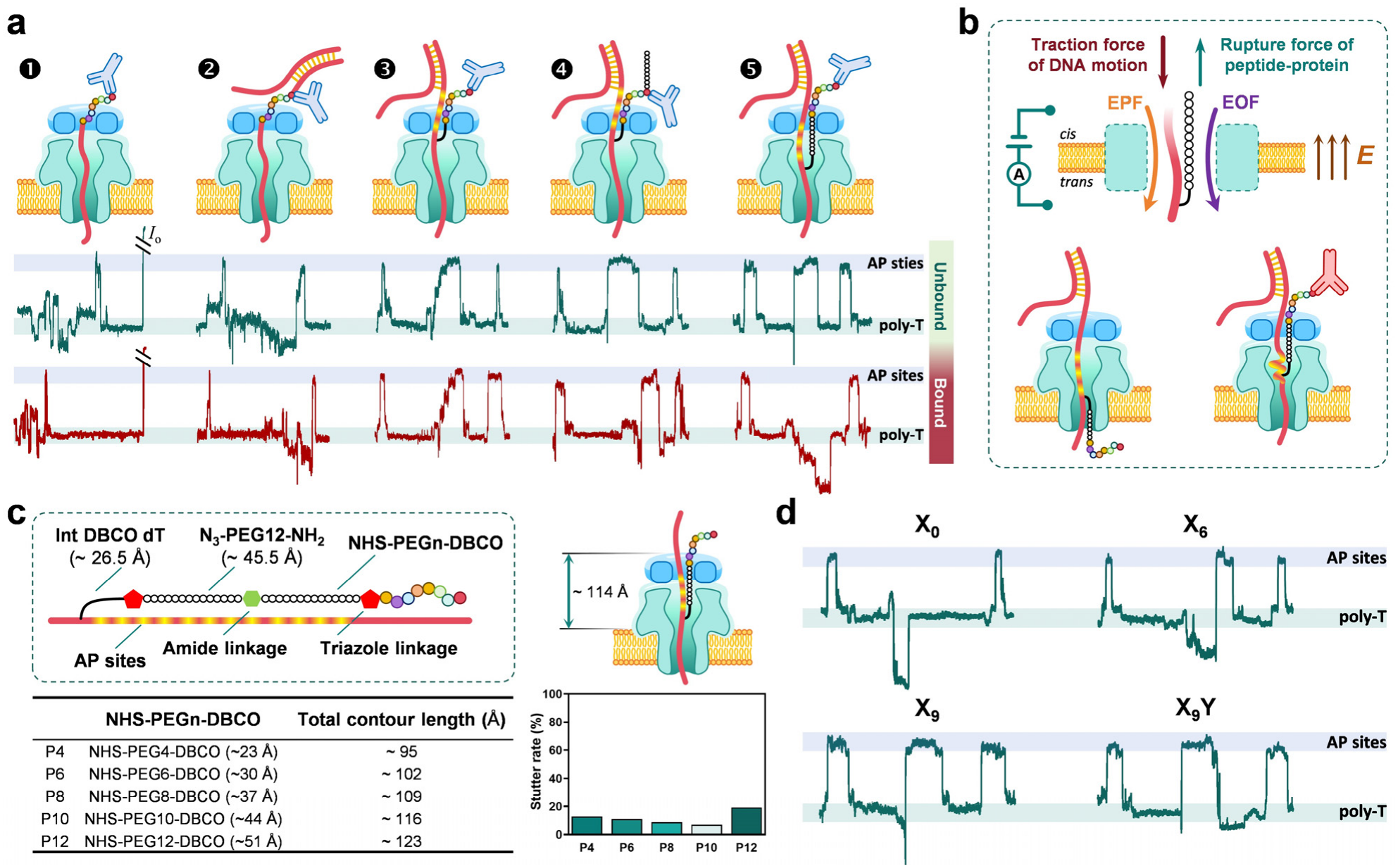
Library optimization and mechanism of SAAC. **a**, Progressive library designs and their corresponding nanopore signal traces for unbound and bound states (FLAG-tag vs. anti-FLAG antibody). The AP sites-induced current peak and poly-T-induced steady current are highlighted in light blue and light green bands, respectively. *❶*: Peptidyl-oligo conjugate; The sensing signal shown below contains a partial DNA1 signature. The read window terminates as the signal returns to the open-pore current (*I*_*0*_), manifesting as a truncated signal. ❷: Oligo-Peptide-Oligo (OPO) library. ❸: Direct lateral conjugation of the peptide to an internal DBCO-modified thymine upstream of the X_9_ region. ❹: Terminal PEG conjugation design based on library ❸. ❺: The optimal OPLP architecture, where the peptide is laterally linked to the internal DNA backbone via a flexible PEG spacer. **b**, Schematic depicting the dynamic forces governing the OPLP library. (Top) The peptide-protein complex is sterically arrested at the *cis* entrance, resisting the electro-osmotic flow (EOF)-driven translocation of the PEG-peptide conjugate. Normal translocation resumes only when the combined forces of helicase ratcheting and EOF/electrophoretic force (EPF) forcefully dissociate the complex. (Bottom Left) Unbound: The PEG is driven by EOF, dragging the PEG-peptide conjugate rapidly through the nanopore and enabling interference-free reading of the X_9_ block. (Bottom Right) Bound: The bulky protein complex is sterically arrested at the *cis* entrance, creating mechanical resistance against the EOF. This stalls both the PEG-peptide translocation and the downstream X_9_ segment, yielding a deep current blockade. **c**, (Top) Schematic of the OPLP library structure and its translocation through the nanopore. The internal DBCO-dT in the DNA template is first coupled with N_3_-PEG12-NH_2_ to form a triazole linkage, then reacted with NHS-PEGn-DBCO ester to form an amide linkage, and finally conjugated to the azide-modified peptide of interest via a triazole linkage. (Bottom) Evaluation of PEG contour lengths and their corresponding signal stutter rates (12.66%, 10.86%, 8.58%, 6.79%, 19.11%). **d**, Impact of the poly-AP region on spatial clearance and signal topology (unbound PRT reads). X_0_: Poly-T sequence lacking AP sites; X_6_: Six consecutive AP sites; X_9_: Nine consecutive AP sites; X_9_Y: Nine AP sites plus one iSp18 spacer. Light blue and light green backgrounds denote the AP sites and poly-T signal windows, respectively.

### Library Design and Mechanism for SAAC

To elucidate the mechanism of SAAC, we designed and compared a series of library architectures using the FLAG-tag/anti-FLAG system (**Fig. 2a**). We first tested the strategy in which single-molecule binding events are directly induced nanopore current perturbations, including our earlier Oligo-Peptide-Oligo (OPO) design, with the peptide target conjugated in line with the DNA strand (**Fig. 2a**, ❶ and ❷). In these sequential configurations, the steric force arising from molecular binding halts the entire construct, manifesting as a delayed current plateau upstream of the binding site (an extension of dwell time), consistent with observations from related DNA-barcoded-probe approaches^19^. This result confirms that the direct-induction strategy relies on a single temporal dimension, whereas dwell-time extensions follow statistically continuous distributions, making it highly ambiguous to assign discrete binding events. We therefore constructed the SAAC, physically separating the binding event from the current perturbation through a progressive series of designs (**Fig. 2a**, ❸–❺). The first step was to realize co-translocation of the target and reporter molecules in a chaperone-like manner, with the peptide directly linked to an internal DBCO-modified thymine immediately preceding the X_9_ region (**Fig. 2a**, ❸). This rigid lateral linkage forced the peptide to co-translocate simultaneously with the DNA backbone, producing a distinct step-like signal; upon antibody binding, however, the steric arrest still merely delayed the upstream DNA signal without altering the overall trace topology, indicating that rigid co-translocation alone is insufficient for signal separation. The complete SAAC configuration further requires a flexible linker whose displacement becomes asynchronous with the motor-driven DNA backbone (**Fig. 2a**, ❹ and ❺). Placing the PEG linker at the peptide terminus (**Fig. 2a**, ❹) rendered the peptide displacement asynchronous with the DNA, yet caused the peptide signal to evade detection entirely, leaving an uninterrupted high-current plateau regardless of antibody presence, whereas antibody binding only delayed the upstream DNA signal without altering the trace topology, so complete signal separation was not achieved. Ultimately, distinct signal inversion was obtained only when the PEG linker was strategically inserted between the internal modified DNA backbone and the target peptide, yielding the optimal OPLP configuration (**Fig. 2a**, ❺). Together, these designs demonstrate that the PEG-mediated flexible tether is indispensable for establishing asynchronous co-translocation that separates peptide and DNA kinetics, translating molecular interactions into clear topological perturbations.

Mechanistically, the dramatic signal inversion observed in this OPLP configuration is predominantly driven by a dynamic interplay of biophysical forces, primarily electro-osmotic flow (EOF) and steric hindrance (**Fig. 2b**). Molecular dynamics simulations predict that the wild-type CsgG constriction acquires anion selectivity and a *cis*-to-*trans* EOF under positive bias through geometrically induced charge accumulation in its side cavities^20^; consistent *cis*-to-*trans* EOF predictions were also obtained for CsgG-3K and CsgG-3K2S mutants^21^. Direct measurements confirmed that the mutant CsgG used in this study likewise exhibits a *cis*-to-*trans* EOF. In the unbound state, the transient nature of the peptide signal (**Fig. 2a**, ❸ versus ❹ and ❺) strongly suggests that the EOF acts on the flexible polymer, driving the PEG-peptide conjugate rapidly through the constriction. Concurrently, the DNA template proceeds at a constant, unperturbed velocity regulated by the motor protein. Conversely, upon antibody binding, the dramatic shift to a deep current blockade indicates a fundamental disruption of this asynchronous translocation process. The bulky peptide-antibody complex is sterically arrested at the *cis* entrance and cannot enter the pore constriction. This mechanical arrest resists the EOF-driven translocation of the PEG-peptide conjugate. Consequently, the downstream DNA reporter (X_9_) is physically prevented from advancing through the sensing region, creating a stalled state that registers as the sustained current blockade. The PEG linker thus provides a flexible tether that desynchronizes the peptide’s translocation from the motor-driven DNA backbone; this asynchrony converts binding-induced steric arrest into a topological signal inversion (**Fig. 2b**). Normal DNA translocation only resumes when the combined forces of helicase ratcheting and EOF/electrophoretic force (EPF) forcefully dissociate the complex. Notably, for ultra-high affinity interactions where these driving forces cannot trigger dissociation, a transient reverse voltage is required to eject the complex and restore the open pore.

Because the PEG linker plays a central role in the SAAC, its length must be optimized to achieve full signal separation; this also demands precise spatial tuning, as the contour length of the PEG linker must approximately span the distance between the helicase entry pocket and the nanopore constriction. Spatially, a shorter linker restricts the spatial freedom of the peptide and disrupts DNA translocation prematurely, causing physical interference before the reporter reaches the sensing zone. An excessively long linker, by contrast, introduces greater molecular crowding that reduces the PEG–peptide transit rate and delays the immediate transmission of the molecular stall. By systematically varying the linker length (**Fig. 2c**, left), we observed that insufficient linker lengths (e.g., PEG4/6/8 combinations, < 110 Å) caused the peptide and DNA to sterically clash within the constriction, introducing severe signal stutters (∼ 10%) even in the absence of antibodies (**Fig. 2c**, right), while overextended linkers (e.g., PEG12, > 120 Å) elevated the signal stutter rate to ∼ 20%. Optimal sensing performance was achieved with an intermediate length (e.g., PEG10, ∼110 Å), which spans the motor-to-constriction gap, ensuring unperturbed unbound translocation while instantaneously transmitting the binding stall to the sensing region.

Complementing the flexible PEG linker, the consecutive AP region serves a dual mechanistic purpose. First, it provides indispensable spatial clearance. Given the nanometer diameter of the CsgG constriction, synchronous passage of intact nucleobases and a peptide is sterically prohibited. When the DNA template consisted entirely of a standard poly-T sequence, 100% of the traces exhibited severe current blockades (**Fig. 2d**, X_0_), mechanically prohibiting PEG-driven rapid peptide translocation. Replacing a segment of the poly-T with six consecutive AP sites (X_6_) provided marginal spatial relief (**Fig. 2d**, X_6_). However, extending this reporter region to nine consecutive AP sites (X_9_), or further incorporating an iSp18 spacer (Y) into X_9_ to provide a larger spatial gap, completely eliminated the structural blockade (**Fig. 2d**, X_9_ and X_9_Y). These progressively widened windows demonstrate that a broader abasic sites span provides the requisite spatial clearance for the PEG-driven transient peptide spike (**Fig. 2d**). More crucially, the AP sites function as an electrical reporter, establishing a high-current baseline that maximizes the dynamic range for the downward signal inversion upon molecular stalling. We further confirmed that this distinct signal dichotomy is highly constant across different physicochemical parameters (K^+^ and ATP concentrations, buffer pH, and temperatures), verifying its broad operational stability.

Overall, the SAAC rests on the concerted action of its designed components. The EOF-driven PEG linker allows the unbound peptide to pass rapidly without perturbing normal DNA translocation; its precisely tuned length ensures that, upon interaction, the mechanical stall is instantaneously transmitted to the sensing region. Simultaneously, the poly-AP reporter provides both the spatial clearance requisite for rapid peptide transit and the electrical baseline necessary for clear signal inversion. Together, this multidimensional design translates continuous single-molecule interactions into a clear-cut, binary topological readout, establishing a highly reliable and versatile framework for nanopore-based interaction profiling.

### Real-time Binding Monitoring and Steady-state Quantification

While the “OPLP” strategy achieves promising discrimination of discrete single-molecule binding states, deriving macroscopic binding affinities requires dynamic, ensemble-level quantification. To capitalize on the inherently high-throughput capacity of the nanopore array, we engineered a continuous-flow microfluidic setup, transforming the conventional static sequencing environment into a dynamic binding monitoring platform. By integrating a customized perfusion system, we enabled the continuous delivery of target proteins at varying concentrations over the membrane-tethered OPLP library (**Fig. 3a**, top). Rather than tracking individual molecules, we continuously monitored the molecular flux across the array, strictly categorizing translocation events as either unbound (PRT) or bound (PIT). This statistical aggregation allowed us to establish a time-dependent “nanopore sensorgram”. In this flow-cell system, the real-time fraction of PIT reads directly mirrors the instantaneous molecular occupancy on the biosensor surface. Consequently, the dynamic accumulation of PIT events over time yields concentration-dependent association curves, which ultimately plateau at corresponding equilibrium binding ratios (**Fig. 3a**, bottom).

**Figure 3.**
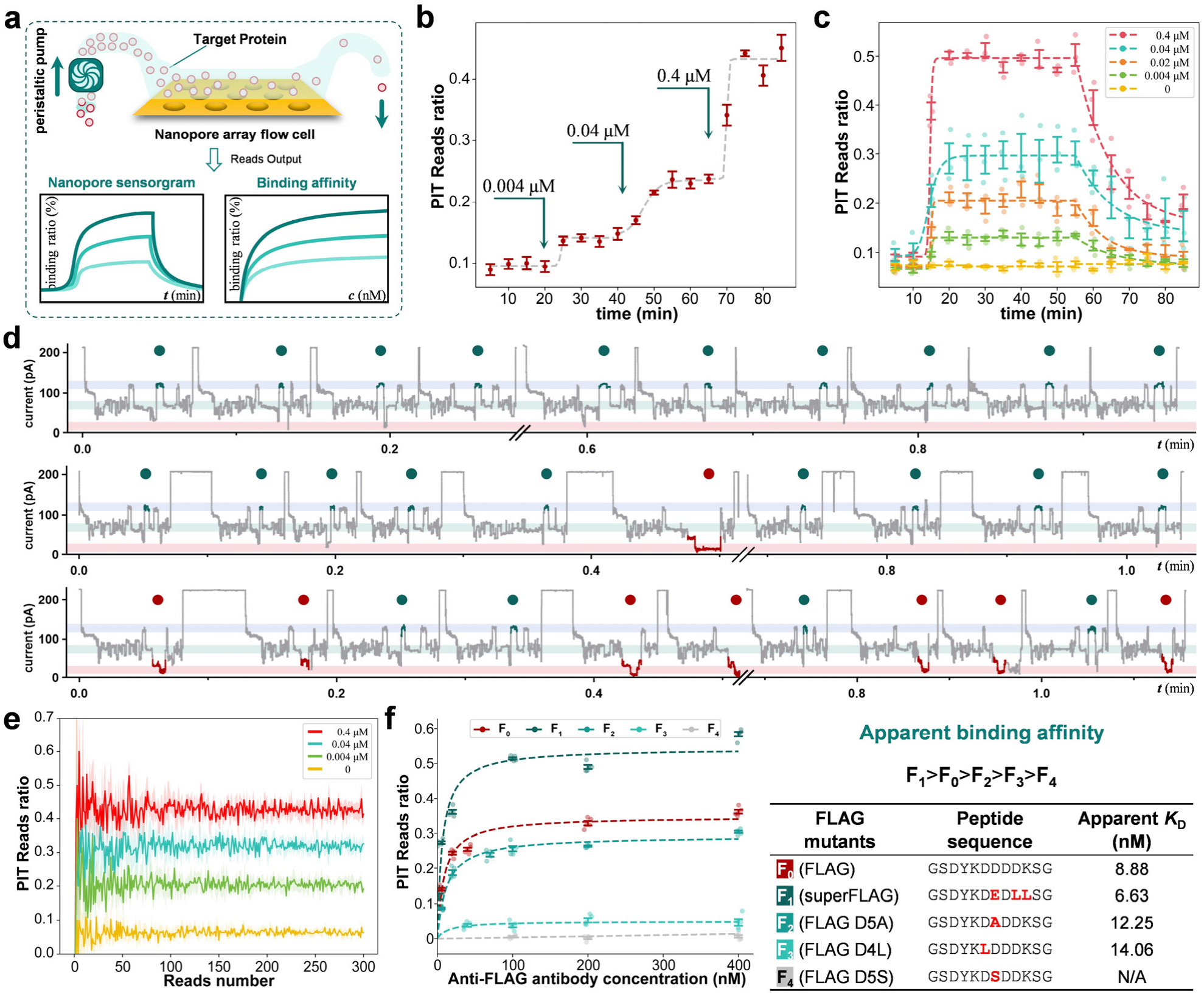
Real-time binding monitoring and equilibrium measurements. **a**, Schematic of the continuous-flow nanopore biosensing platform. The detection buffer containing the target protein was introduced into the flow cell of the high-throughput nanopore array chip using a peristaltic pump, enabling real-time quantification of PRT and PIT reads. Continuous dynamic perfusion generates a time-dependent “nanopore sensorgram”, while off-chip pre-equilibration yields steady-state binding curves for apparent affinity determination. **b**, Single-cycle titration. Following initial library capture (15 min), the array is sequentially perfused with increasing concentrations of the anti-FLAG antibody (0.004, 0.04, and 0.4 μM). Detection is performed for either 20 or 25 min under each condition, and the PIT reads ratio is calculated every 5 min, revealing rapid, step-wise re-equilibration. Data are presented as mean ± SD (n = 4). **c**, Multi-cycle steady-state profiling. The OPLP library is loaded onto a nanopore array chip and captured for 10 min. Then the detection buffer containing anti-FLAG antibody is continuously perfused at a constant flow rate (0.1 mL/min) for 45 min. Subsequent switching to an antibody-free buffer (30 min) induces progressive signal decay. Five experiments are performed using antibody concentrations of 0, 0.004, 0.02, 0.04, and 0.4 μM. Data points represent the PIT read fraction calculated every 5 min. Data are presented as mean ± SD (n = 3). **d**, Raw electrical traces under equilibrium conditions. To extract steady-state parameters, the OPLP library is pre-incubated with the antibody (1 h) prior to a 30 min on-chip measurement. Representative traces at varying concentrations (top: 0; middle: 0.002 μM; bottom: 0.1 μM) demonstrate automated event classification. Green dots/traces denote unbound PRT reads (light blue background: poly-AP current peak; light green background: poly-T steady current). Red dots/traces denote bound PIT reads, featuring the characteristic poly-AP signal inversion (light red background: current trough). **e**, Assessment of statistical convergence. Under steady-state measurements, the calculated PIT read fraction is plotted as a function of total analyzed reads across varying antibody concentrations (0, 0.004, 0.04, and 0.4 μM). **f**, Steady-state determination of apparent *K*_D_. (Left) Equilibrium PIT read ratios for the wild-type FLAG-tag peptide and four structural mutants plotted against antibody concentration. Dashed lines represent fits to a standard Langmuir binding isotherm. (Right) Apparent *K*_D_ fitting results for FLAG-tag and four mutant peptides with the anti-FLAG antibody are shown, enabling quantitative comparison of binding affinities.

The real-time, reversible nature of the peptide-protein interactions was captured with temporal fidelity. To test this analytical capability, we evaluated the FLAG-tag/anti-FLAG model using single-cycle titration and multi-cycle steady-state profiling. Under single-cycle titration, where sequential concentration escalations of the antibody were perfused, the nanopore array responded with rapid, step-wise elevations in the PIT reads fraction, recapitulating the classic step-function response of dose-dependent binding (**Fig. 3b**). Furthermore, during multi-cycle profiling across a defined concentration range (0 to 0.4 μM), independent perfusions of the antibody yielded a distinct family of exponential association curves. As anticipated, the steady-state plateaus scaled with the applied concentration, reflecting a higher molecular occupancy at elevated doses. Correspondingly, immediate switching to an antibody-free perfusion buffer in each cycle triggered a progressive signal decay, driving the system back toward its unbound baseline (**Fig. 3c**). This rapid, bidirectional responsiveness confirms that the nanopore sensorgram can systematically resolve the full continuous landscape of molecular association, concentration-dependent equilibrium, and dissociation.

Beyond real-time binding monitoring, this single-molecule counting strategy also enables the derivation of apparent dissociation constants (*K*_D_) through equilibrium binding measurements^22,23^. To establish thermodynamic equilibrium prior to nanopore sensing, we pre-incubated the OPLP library with varying concentrations of the target antibody off-chip. Under this configuration, the continuous sequencing traces exhibited distinguishable binary topographies, toggling between unbound high-current states and bound-state current blockades (**Fig. 3d**). Notably, this approach renders the detection of single-molecule binding events as straightforward as reads counting in a standard DNA sequencing run.

Given the inherent presence of interfacial system noise, initial state fluctuations, and the stochastic nature of single-molecule sampling, we systematically evaluated the PIT reads fraction as a function of total analyzed reads. We found that accumulating a threshold of approximately 100 reads per run is sufficient to achieve statistical convergence, which effectively mitigates random errors and ensures reproducible quantification (**Fig. 3e**). Having defined this statistical boundary, we determined the apparent *K*_D_ for the wild-type FLAG-tag peptide and four synthesized structural mutants^17,18,24^. Whereas our conventional target-enrichment methodologies only offer relative affinity rankings, this pipeline explicitly outputs quantitative thermodynamic metrics^17,18^. By fitting the concentration-dependent equilibrium PIT reads ratios to a standard Langmuir binding isotherm, we extracted and directly compared the thermodynamic constants across the five variants (**Fig. 3f**). Ultimately, this structural engineering repurposes high-throughput DNA sequencing systems into quantitative, single-molecule biosensors, providing a highly scalable paradigm for biomolecular interaction profiling.

### Profiling Diverse Ligand-Target Interaction Modalities

Having established the quantitative fidelity of the SAAC-based platform with the FLAG-tag/anti-FLAG model, we sought to demonstrate its broader analytical versatility. The inherent modularity of the OPLP architecture allows it to interface with distinct ligand-target classes. To validate this adaptability, we applied the platform to four representative scenarios, N-terminal amino acid recognition, small-molecule drug engagement detection, single-reaction multiplexed linear epitope mapping, and the characterization of an oncoprotein-peptide interaction.

We first explored specific recognition using the N-end rule adapter protein ClpS2M1, a model previously utilized for single-molecule protein sequencing^25^. Consistent with orthogonal SPR validation^26^, our system cleanly resolved the differential binding preferences of ClpS2M1 towards varying N-terminal residues. Peptides containing an N-terminal phenylalanine (F) or tyrosine (Y) yielded markedly elevated PIT read ratios, with F exhibiting the strongest response, while N-terminal arginine (R) produced no detectable binding (**Fig. 4a**). Given that different ClpS mutants exhibit distinct binding capacities for terminal amino acids^27–29^, this platform provides a readout for the screening and engineering of novel N-end rule recognition proteins.

**Figure 4.**
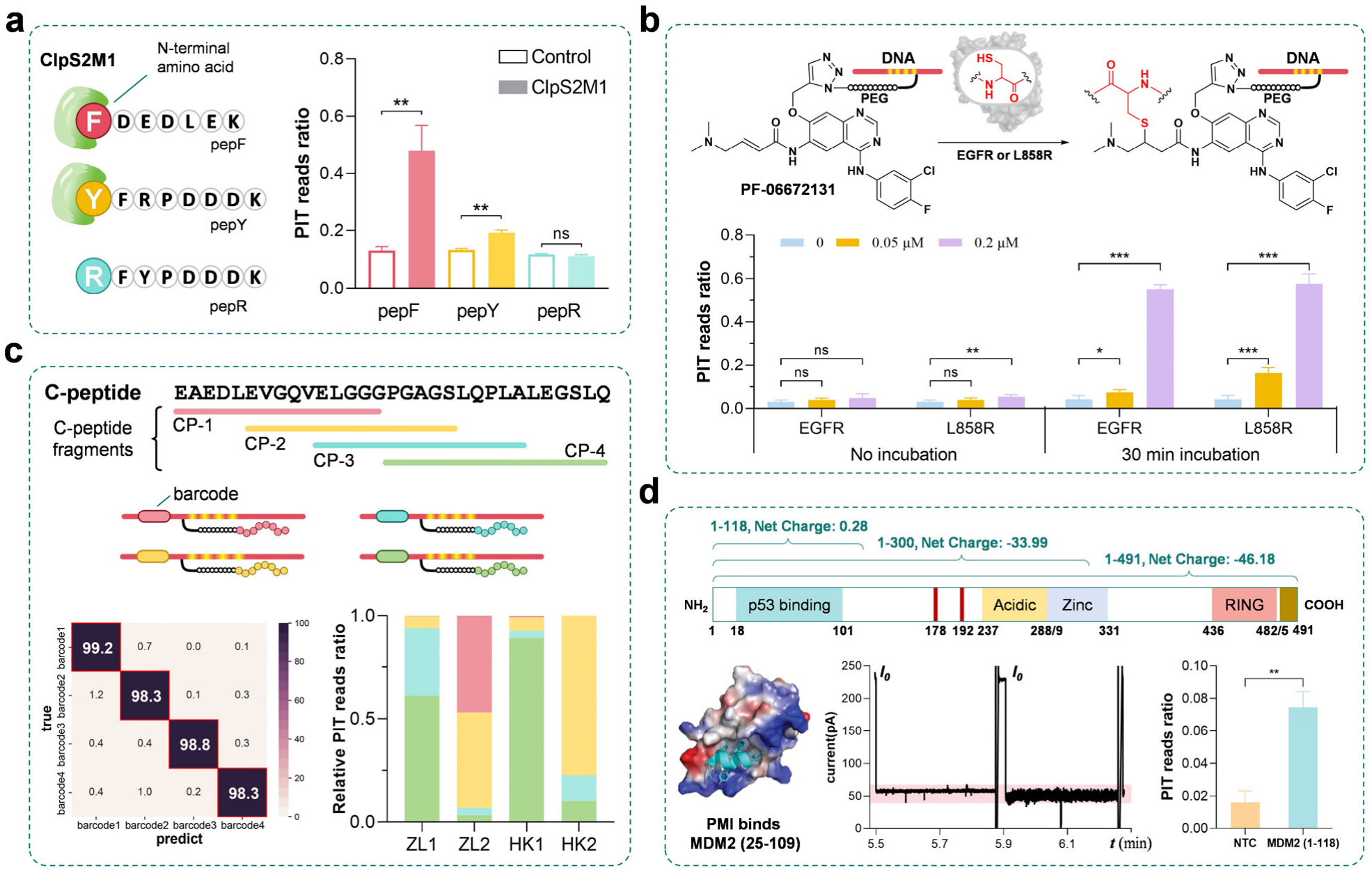
Profiling diverse molecular interaction modalities. **a**, Peptide N-terminal amino acid recognition. (Left) Schematic of the adapter protein ClpS2M1 selectively engaging specific N-terminal phenylalanine (F) or tyrosine (Y). (Right) PIT reads ratio for peptides containing an N-terminal F, Y, or R, measured in the absence (Control) and presence (5 μM) of ClpS2M1. Data are presented as mean ± SD (n = 5). Statistical significance was determined by a two-tailed Mann-Whitney *U* test: ** p < 0.01; ns, not significant (p ≥ 0.05). **b**, Covalent small-molecule target engagement detection. (Top) Schematic of PF-06672131 interacting with EGFR or the EGFR_L858R mutant. The acrylamide warhead of PF-06672131 undergoes a Michael addition with the thiol (−SH) group of Cys797, forming an irreversible covalent bond. The PF-06672131 molecule is conjugated to an internal DBCO-modified thymine on the DNA backbone via PEG linker through CuAAC reaction. (Bottom) PIT reads ratio measuring the concentration- (0, 0.05, and 0.20 μM) and time-dependent (0 and 30 min) binding of PF-06672131 to wild-type EGFR and the L858R mutant. Data are presented as mean ± SD (n = 5). Only comparisons between each treatment concentration and the control (no protein added) are shown. PIT reads ratios were logit-transformed and analyzed by one-way ANOVA with Dunnett’s adjustment. ns, p ≥ 0.05; *, p < 0.05; **, p < 0.01; ***, p < 0.001. **c**, Single-reaction multiplexed linear epitope mapping. (Top) Four overlapping fragments (CP-1 to CP-4) of a model 31-amino acid C-peptide were integrated into uniquely barcoded OPLP libraries. (Bottom left) The four libraries were initially sequenced individually, establishing a baseline CNN classification model that achieved an identification accuracy of 98.67% based on raw barcode electrical signatures. (Bottom right) The equimolar library pool was incubated independently with each commercial antibody pair (ZL1/ZL2 and HK1/HK2) for 1 h prior to nanopore sequencing. Following algorithmic demultiplexing of the reads, the peptide fragment exhibiting the highest relative PIT read ratio was explicitly identified as the specific binding epitope for each respective antibody. **d**, Evaluation of oncoprotein-peptide interactions. (Top) Structural domains and corresponding net charges of full-length MDM2 (1-491) and its tailored truncations (1-300, 1-118). (Bottom left) Crystal structure of the PMI binder in complex with MDM2 (25-109) (PDB: 3EQS). (Bottom middle) Highly negative net charged full-length MDM2 (1-491) induces severe nanopore clogging during electrophoretic capture, which can only be restored to open-pore current by applying a negative voltage. The current blockade induced by the protein is highlighted with a light red background. (Bottom right) PIT reads ratio measured for the MDM2 (1-118) protein binding to the PMI-OPLP library. Reactions lacking the target protein were utilized as a negative control (NTC). Data are presented as mean ± SD (n = 5). Statistical significance was determined by a two-tailed Mann-Whitney *U* test: ** p < 0.01.

Expanding beyond canonical peptide-protein interactions, this method is also readily adaptable to assessing small-molecule target engagement. We conjugated the DNA backbone with PF-06672131, an alkynylated Afatinib derivative that irreversibly inhibits the epidermal growth factor receptor (EGFR) through covalent Michael addition at Cys797 residue^30^. By monitoring the temporal and concentration-dependent dynamics, the nanopore array quantified the covalent engagement of this small-molecule warhead with both wild-type EGFR and the L858R mutant^31^ (**Fig. 4b**), thereby extending the sensing repertoire to include drug-like small molecules.

To fully exploit the massive parallelism of the nanopore array, we introduced a sequence-barcoding strategy. Unlike previously reported target-enrichment assays that process one interaction per run^17,18^, we designed four uniquely barcoded OPLP libraries containing overlapping C-peptide fragments. We employed a Convolutional Neural Network (CNN) classifier (averaging 98.67% accuracy) on the raw electrical morphologies of the barcodes, achieving a highly accurate, basecaller-independent workflow. After equimolar pooling and a single incubation step, automated signal demultiplexing mapped the respective epitopes of commercial antibodies directly from the complex mixture. The platform accurately assigned fragment CP-4 for the ZL1 antibody, CP-1 and CP-2 for ZL2, CP-4 for HK1, and CP-2 for HK2 (**Fig. 4c**); these results were further corroborated by mass spectrometry.

Finally, we evaluated a biologically critical oncology model: the interaction between the p53-binding domain of the oncoprotein MDM2 and its potent peptide inhibitor, PMI (TSFAEYWNLLSP)^32^. MDM2 negatively regulates the tumor suppressor p53, making the structural disruption of this interaction a premier target in cancer therapeutics^33^. Importantly, testing this system exposed the boundary conditions of the assay. Initial evaluations using full-length MDM2 (1-491) and a truncated variant (1-300) showed that, in the standard pH 8.0 sequencing buffer, these fragments carried highly negative net charges of approximately −46 and −34 respectively. Consequently, they were forcefully driven into the nanopore lumen during electrophoretic capture, causing severe pore clogging; however, the open-pore current could be restored by negative-voltage-driven ejection **(Fig. 4d)**. By mitigating these charge effects through the use of a truncation, MDM2 (1-118), we restored stable translocation dynamics. This optimization yielded significantly elevated PIT reads ratios for the PMI binder relative to controls (**Fig. 4d**), establishing a reliable structural model for the subsequent high-throughput screening of novel MDM2 inhibitors.

### AI-guided *de novo* peptide screening via nanopore-coupled molecular display

Re-evaluating the OPLP library architecture, we noted its topological resemblance to mRNA display, which is a widely established technology that utilizes mRNA-peptide fusions for the high-throughput discovery of functional peptides. Having validated the SAAC using chemically synthesized peptides, we sought to further exploit this methodology to unlock its potential for real-world biological applications. Given that the motor protein in our current sequencing chemistry is incompatible with RNA translocation, we adopted a modified cDNA display strategy that mirrors the OPLP library while remaining compatible with *in vitro* transcription, translation and reverse transcription^16^. In synthetic biology, the Design-Build-Test-Learn (DBTL) cycle is a classical framework employed to iteratively develop diverse biological libraries and valuable pharmaceutical molecules^34–36^. We further integrated AI-driven computational prediction (Design) and biological library synthesis (Build) with our high-throughput nanopore affinity profiling and structural analysis (Test and Learn) to close a DBTL loop. In practice, this setup enables conventional nanopore sequencing platforms to function as practical screening tools for *de novo* therapeutic peptides (**Fig. 5a**).

**Figure 5.**
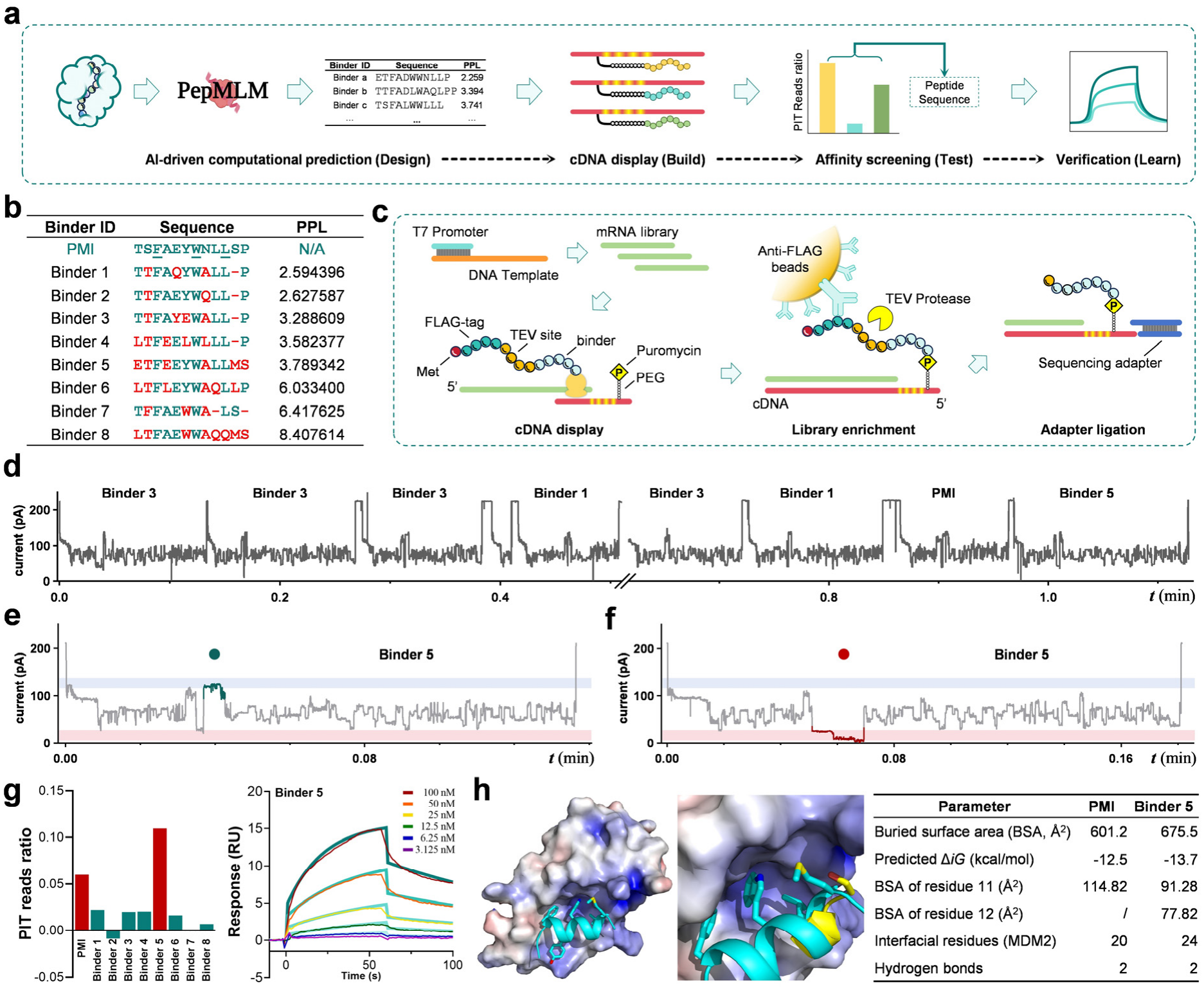
Nanopore cDNA display-based screening of *de novo* peptide binders. **a**, AI-driven, nanopore-based DBTL workflow. Using the PMI-MDM2 interaction as a model, candidate sequences generated and ranked by PepMLM (Design) are physically constructed into OPLP libraries via cDNA display (Build). These multiplexed libraries undergo high-throughput nanopore affinity screening (Test), followed by independent empirical validation and structural characterization of top-performing hits (Learn). **b**, AI-guided generation of candidate binders using PepMLM. The MDM2 (25-109) sequence was inputted for directed generation. Generated sequences were ranked by pseudo-perplexity (PPL), and the top eight candidates with the lowest PPL scores were selected. Sequence alignments against the canonical PMI positive control are shown, with divergent amino acid residues highlighted in red. Underlined Phe3/Trp7/Leu10 indicate the conserved residues in PMI. **c**, Workflow for cDNA display library preparation. Equimolar mixtures of chemically synthesized cDNA templates are *in vitro* transcribed into mRNA via the T7 transcription system. A puromycin-conjugated DNA oligonucleotide, pre-assembled with a PEG linker and an AP-sites reporter, is annealed to the mRNA 3′ ends prior to translation. Subsequent reverse transcription yields stable peptide-cDNA fusions. Leveraging the engineered N-terminal FLAG-tag and protease cleavage site (ENLYFQ|S), the molecular complexes are enriched via anti-FLAG magnetic beads and specifically released by TEV cleavage to finalize the multiplexed OPLP library. **d**, High-throughput nanopore sensing and demultiplexing. Representative raw sequencing traces are shown, demonstrating the classification of individual reads corresponding to PMI, Binder 1, Binder 3, and Binder 5. **e** and **f**, Representative single-molecule nanopore sensing traces of Binder 5 in the unbound (**e**) and bound (**f**) states. The high-current peak induced by the AP-sites reporter (unbound state) is highlighted in green trace with a light blue background, whereas the inverted signal forming a deep current trough (bound state) is highlighted in red trace with a light red background. **g**, PIT reads ratio and SPR validation. Left: Statistical distribution of net binding frequencies (PIT reads ratio) across candidate binders. Each ratio is corrected by subtracting its respective target-free background baseline. Binder 5 emerges as the top hit, exhibiting a binding frequency comparable to the PMI positive control. Right: SPR sensorgram detailing the binding kinetics between chemically synthesized Binder 5 and MDM2 (1–118), yielding a *K*_D_ of 19.8 nM. **h**, Structural basis of Binder 5. Left: Representative 3D structure of the Binder 5-MDM2 complex with the lowest energy score, predicted by HADDOCK. Middle: Magnified view of the C-terminal interface. The α-helical backbone of Binder 5 is shown in blue, overlaid with the C-terminal three residues of the canonical PMI peptide (yellow, derived from PDB data) to highlight the enhanced burial of the extended Binder 5 C-terminus. Right: Summary of key predicted biophysical parameters comparing Binder 5 and PMI, including total buried surface area (BSA), interface free energy (*Δ*_*i*_*G*), specific BSA of the C-terminal residues (Met11/Ser12), the number of interacting residues on the receptor side, and the intermolecular hydrogen bond count.

In the “Design” phase, we deployed PepMLM, a target-conditioned peptide language model, to computationally generate *de novo* binders for the p53-binding domain of MDM2^37^. We generated candidate peptides (8 to 12 amino acids) and ranked them using pseudo-perplexity (PPL), a confidence metric in which lower scores indicate a higher conditional likelihood of target compatibility. To prevent electrokinetic interference during nanopore translocation, sequences containing highly basic residues (lysine and arginine) or unknown tokens (X) were strictly filtered. From the deduplicated pool, the top eight candidates with the lowest PPL scores were selected. Sequence analysis revealed a strong enrichment of hydrophobic and aromatic residues. Crucially, these AI-generated candidates independently converged on a canonical F-x-x-x-W-x-x-L binding motif, akin to the established PMI positive control^32^. This structural convergence indicates that the PepMLM model successfully captured the essential biophysical determinants for MDM2 recognition directly from sequence data (**Fig. 5b**).

To physically link sequence identity to binding phenotype (the “Build” phase), we designed cDNA templates encoding the eight AI-predicted candidates alongside the PMI positive control. These sequences were codon-optimized for the *Escherichia coli* (*E. coli*) *in vitro* translation system. To facilitate downstream purification and library release, a modular N-terminal sequence was engineered upstream of the candidate binders, comprising a start codon (Met), a FLAG-tag, and a protease cleavage site (ENLYFQ|S). A pooled DNA template encoding these constructs was utilized for *in vitro* transcription. Subsequently, a puromycin-conjugated DNA oligonucleotide, engineered with the PEG linker and AP-sites reporter, was annealed to the mRNA 3′ ends. Following translation and puromycin-mediated crosslinking, reverse transcription yielded stable peptide-cDNA fusions. After anti-FLAG beads enrichment and subsequent TEV protease cleavage to release the molecular complexes, standard nanopore sequencing adapters were ligated to finalize the multiplexed library (**Fig. 5c**).

During the “Test” phase, the sequencing was initially performed in the absence of the target protein to eliminate potential batch effects. This target-free period captured translocation traces, enabling our customized CNN classifier to demultiplex the pooled sequences and independently record the intrinsic background baseline for each specific library. The raw traces shown in **Figure 5d**, typically initiated with the motor-driven adapter sequence, followed by an ∼110 pA reference peak generated by the X_4_ spacer, transitioned into the AP-site reporter region, and concluded with the cDNA sequence. Following baseline acquisition, 0.4 μM MDM2 (1–118) was infused into the same flow cell for incubation and subsequent sensing. Notably, upon MDM2 engagement, representative sequencing traces of Binder 5 demonstrated that the AP-site reporter region inverted from a high-current peak (**Fig. 5e**) to a deep current trough (**Fig. 5f**), providing an unambiguous binary readout of single-molecule binding states.

We calculated the net binding frequency for each sequence by subtracting its initial target-free baseline from the final PIT reads ratio. Quantitative ranking based on these net ratios identified Binder 5 as the most prominent hit (**Fig. 5g**, left). SPR confirmed binding with a *K*_D_ of 19.8 nM, an order of magnitude lower than that of the PMI control under comparable conditions (**Fig. 5g**, right). To elucidate the structural basis of this interaction, AlphaFold2-Multimer and PDBePISA were employed for complex prediction and interfacial analysis^38,39^. The predicted complex revealed that Binder 5 forms a substantially larger and more energetically favorable interface with MDM2 compared with the canonical PMI peptide (**Fig. 5h**). While both peptides share a conserved hydrophobic core (Phe3/Trp7/Leu10) deeply buried at the interface and possess an equal number of intermolecular hydrogen bonds, the extended C-terminus of Binder 5 recruits additional receptor residues into the binding pocket, raising the count of receptor-side interfacial residues from 20 to 24. Consistent with this observation, molecular-docking calculations supported a model in which the C-terminal residues Met11 and Ser12 of Binder 5 insert deeper into the rim of the MDM2 pocket^40,41^ (**Fig. 5h**). PDBePISA calculations estimated an extra 74 Å^2^ of buried surface area for Binder 5, accompanied by a more favorable predicted interface free energy (*Δ*_*i*_*G*, from −12.5 to −13.7 kcal/mol). This structural expansion creates stronger van der Waals contacts (**Fig. 5h**) that collectively outweigh potential desolvation penalties, culminating in the binding affinity observed *in vitro*.

## Conclusions

We have established the SAAC as a general mechanism that departs from the direct-induction paradigm. Rather than the binding complex itself producing the current signal, target binding is mechanically transduced through an independent reporter. In this scheme, a PEG-tethered peptide is rapidly driven through the constriction by EOF independently of the motor-controlled DNA backbone, such that target binding at the pore entrance is mechanically transduced into a topological inversion of a standardized reporter signal. The specific contour length of the PEG linker transmits this steric arrest to the DNA, tethering the poly-AP reporter induces its accumulation in the sensing region and producing a persistent current trough. Because the readout is carried by the reporter rather than by the binding complex itself, the sensing interface becomes universal and system-independent, and any target amenable to DNA conjugation can in principle be profiled. Implemented as the OPLP library, SAAC adapts standard nanopore arrays for quantitative single-molecule interaction profiling. A single classification algorithm automatically sorts every translocation event into unbound PRT or bound PIT reads, establishing a universal and scalable readout pipeline. Its modularity spans equilibrium affinity determination, N-terminal recognition, covalent small-molecule engagement and multiplexed epitope mapping, while DNA barcoding enables pooled, multiplexed assays. Coupled with AI-driven sequence design and cDNA display, SAAC closes the DBTL cycle that delivered a structurally validated *de novo* binder for MDM2, illustrating a practical route from sequence to functional peptide.

Despite its broad utility, the electrokinetic nature of nanopore sensing imposes biophysical constraints^42,43^. Highly negatively charged target proteins can disrupt local electrophoretic forces and cause pore clogging, currently necessitating the optimization of target constructs. Similarly, this electrokinetic dependence restricts the analysis of peptides rich in positively charged residues^44^ (e.g., lysine or arginine). Furthermore, accommodating the rapid translocation of longer peptides (e.g., >30 amino acids) will require additional optimization of the reporter region, such as expanding the poly-AP sites or introducing spacers, to provide sufficient molecular clearance. Looking forward, the SAAC framework is compatible with emerging direct RNA nanopore sequencing, which could enable screening of mRNA-peptide fusions^45^. Ultimately, once refined to accommodate larger and more diverse libraries, this approach positions quantitative single-molecule interaction profiling as a routine, scalable component of iterative functional binder discovery.

## Materials and Methods

### General materials

All oligonucleotides used for nanopore sensing were synthesized by GCATbio (Changzhou, Jiangsu, China) and Sangon Biotech (Shanghai, China). All peptides were synthesized by GCATbio (Changzhou, Jiangsu, China), GenScript (Nanjing, Jiangsu, China) and WuXi AppTec (Shanghai, China). All kits, reagents, solvents, buffers, and dyes were purchased from GCATbio (Changzhou, Jiangsu, China), BBI Life Sciences (Shanghai, China), Beyotime (Shanghai, China), FineTest (Wuhan, China) and Sangon Biotech (Shanghai, China). The recombinant ClpS2M1 (R36M/E37S) protein was expressed in *E. coli*, and then purified from high-pressure-homogenized cell lysate by sequential HisTrap FF, HiTrap CaptoQ, and Superdex 75 gel-filtration chromatography, yielding a final protein concentration of 0.827 mg/mL. Commercial antibodies were sourced as follows: anti-FLAG antibody (Sigma-Aldrich, Cat: F1804); ZL1 (HeavyBio, Cat: HA127-1M); ZL2 (HeavyBio, Cat: HA127-2M); HK1 (Cnpair Biotech, Cat: M307299); HK2 (Cnpair Biotech, Cat: M307300). Other material sources are indicated in the main text.

### Library preparation

For the OPLP library, the PEG-modified oligonucleotide scaffold was prepared via a two-step conjugation procedure. Briefly, an internal DBCO-dT modified oligo (Oligo1, 3, 5, or 7) was first reacted with N_3_-PEG_12_-NH_2_ (Qiyue Biology, Cat: R-DRAA1) at a 1:3 molar ratio in 1× PBS at 25 °C for 3 h. The resulting oligo-PEG_12_-NH_2_ intermediate was then conjugated with NHS-PEG_n_-DBCO ester (PEG_4_, MCE, Cat: HY-140272; PEG_6_, Qiyue Biology, Cat: R-BC-28; PEG_8_, Qiyue Biology, Cat: R-BC-23; PEG_10_, Qiyue Biology, Cat: R-BC-27; PEG_12_, Qiyue Biology, Cat: R-BC-25) at a 1:10 molar ratio in 0.5 M NaHCO_3_ (pH 8.0) at 25 °C for 0.5 h, yielding the OPL-DBCO conjugate. The mixture was buffer-exchanged into 1× PBS using a 10,000 MWCO centrifugal filter and stored at −20 °C. OPL-DBCO was coupled with the azide-modified target peptide at a 1:3 molar ratio in 1× PBS at 25 °C for 3 h to form the OPLP conjugates. For purification, the reaction mixture was resolved by 20% polyacrylamide gel electrophoresis. The target band was excised and eluted overnight in an elution buffer (10 mM Tris-HCl, 0.1 mM EDTA, pH 8.5) at 37 °C. The eluted OPLP complexes were recovered using a Monarch^®^ PCR & DNA Cleanup Kit (NEB, Cat: T1030S). Subsequently, the purified OPLP conjugates were hybridized with their complementary oligo strands (Oligo2, 4, 6, or 8). Finally, sequencing adapters that have attached T4 Dda helicase motors were ligated to the hybridized OPLP conjugates using T4 DNA ligase (GCATbio, Cat: LS-EZ-E-00008P) at 25 °C for 0.5 h.

For the progressive library series, Library ❶: a terminal DBCO-modified oligo (Oligo9) was coupled with the azide-modified target peptide at a 1:3 molar ratio in 1× PBS at 25 °C for 3 h. Library ❷: Oligo9 and Oligo10 were simultaneously conjugated to the two termini of the peptide with cDNA (Oligo11) assistance (see Wang et al., 2026 for details). Library ❸: an internal DBCO-dT modified oligo (Oligo1) was coupled with the azide-modified target peptide at a 1:3 molar ratio in 1× PBS at 25 °C for 3 h. Library ❹: based on Library ❸, the peptide was extended at its N-terminus with a PEG linker. The resulting conjugates were purified, hybridized, and ligated with sequencing adapters following the same procedures described above.

For the small-molecule library, the Oligo1 scaffold was prepared identically as described above, except that NHS-PEG_10_-DBCO was replaced with N_3_-PEG_10_-NHS (MCE, Cat: HY-140217) in the second conjugation step, yielding the azide-functionalized OPL-N_3_. Then OPL-N_3_ was conjugated with the alkyne-functionalized small molecule PF-06672131 (MCE, Cat: HY-138916) via copper(I)-catalyzed azide–alkyne cycloaddition (CuAAC). Briefly, OPL-N_3_ was mixed with the alkyne-modified small molecule at a 1:5 molar ratio in 0.5 M TEAA buffer, followed by the addition of CuSO_4_, sodium L-ascorbate, and TBTA at a molar ratio of OPL-N_3_ : CuSO_4_ : sodium L-ascorbate : TBTA = 1/5/50/10. The reaction was incubated at 25 °C for 12 h. The resulting conjugates were purified, hybridized, and ligated with sequencing adapters following the same procedures described above.

### Peptide sensing

The prototype device incorporates 256 independent channels compatible with a microwell chip array containing 256 discrete microwells (∼ 200 µm pitch, ∼ 28.9 pores/mm^2^ density). Before each experiment, CsgG nanopore mutant (Y51A/F56Q/ R97W/R192D) was inserted into lipid bilayers. A sequencing buffer (0.5 M KCl, 10 mM HEPES, 0.5 mM ATP, 1 mM MgCl_2_, pH 8.0) was perfused through the system to remove excess transmembrane proteins^17,18^. To evaluate the binding interactions between the prepared OPLP libraries and the target protein, a sample mixture was prepared by combining 5 μL of the OPLP library, 3 μL of anchor DNA (1 μM), and 292 μL of sequencing buffer. The target protein was subsequently added to the mixture to reach the desired final concentration, and the resulting solution was incubated at 25 °C for 1 h. Following this pre-incubation, 300 μL of the library-protein mixture was slowly pumped into the chip via the sample loading port. After a 10-min incubation at 25 °C, a constant voltage of 180 mV was applied, and sensing data were recorded at a sampling rate of 5 kHz. A reversed membrane potential was used to help remove blockages from the pores.

For the continuous-flow nanopore biosensing assay, a peristaltic pump was installed upstream of the flow cell. The pump continuously infuses a sequencing buffer into the flow cell at a constant flow rate of 0.1 mL/min. The sequencing buffer contained a defined concentration of anti-FLAG antibody and was pre-equilibrated to 25 °C prior to infusion. A waste line was connected to the flow cell outlet to continuously remove effluent.

### Morphology-based reads classification

To distinguish between target protein-bound and unbound OPLP library events, we applied a morphology-based classification strategy. For each raw current trace, a reference amplitude *I*_*polyT*_ was defined as the mean current within a 200 ∼ 1,000 points segment corresponding to the polyT region. The entire signal was then normalized according to:

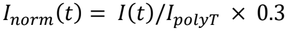

where the scaling factor 0.3 reflects the empirically observed ratio of the polyT-region current to the open-pore current (*I*_*polyT*_*/I*_*0*_ ≈ 0.3). To ensure uniform input dimensions, all normalized traces were resampled to a fixed length of 500 data points via linear interpolation. Subsequently, *k*-means clustering (*k* = 2) was performed using soft-DTW divergence as the distance metric. This approach accounts for temporal misalignments and captures morphological differences by quantifying the dissimilarity between each sequence and the cluster centroids during iterative optimization, thereby partitioning the data into discrete PRT and PIT populations.

### Apparent K_D_ evaluation

Following the precise classification of single-molecule signals, the binding fraction (*Y*) at equilibrium was calculated as the ratio of binding events to the total number of valid translocation events. To systematically evaluate the binding affinity, titration measurements were conducted across at least five distinct concentrations of the target protein (*X*). The concentration-dependent binding fractions were plotted against the corresponding target protein concentrations and subsequently fitted to a one-site specific binding model (Langmuir isotherm) via non-linear regression using the following equation:

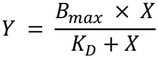

where *Y* represents the observed binding ratio, *X* denotes the concentration of the target protein, *K*_D_ is the equilibrium dissociation constant, and Bmax corresponds to the theoretical saturation plateau.

### CNN model training

For all multiplexed assays, individual OPLP libraries were first sequenced independently to establish reference signal profiles for CNN-based classification. This included four libraries encoding overlapping C-peptide fragments for epitope mapping and nine constructs encoding AI-designed binders 1–8 and the PMI control for cDNA display screening. Current signals corresponding to the DNA1 or cDNA region were extracted and normalized through dividing by *I*_*0*_. The resulting traces were uniformly downsampled to 1,000 time points and used 80% of the dataset to train a classifier based on the CNN architecture described in previous work^17,46^. After training, the model was evaluated with the remaining 20% of the dataset.

### Peptide binders generation by PepMLM

Peptide binders against MDM2 were designed using PepMLM, a peptide binder design algorithm via masked language modeling. The tokenizer and model were loaded via the Hugging Face Transformers library. We employed the amino acid sequence spanning residues 25-109 of MDM2 as the target sequence and generated peptide binders of lengths 8-12, guided by the prior knowledge that PMI consists of 12 amino acids. For a given length *m*, a masked segment of [MASK] tokens in length *m* was appended to the target sequence. The model produced logits for each masked position, and residues were sampled via top-*k* sampling with *k* = 5: only the five most probable amino acids were retained, converted to probabilities by softmax, and one token was drawn from the resulting categorical distribution. For each length, eight independent samples were collected, yielding a total of 40 candidates. Each generated peptide was re-scored by peptide-region pseudo-perplexity (PPL), a metric from PepMLM to score binders given a target protein sequence. Candidates containing X, K, or R were removed, duplicates were discarded, and the remaining peptides were ranked by ascending pseudo-perplexity. The top eight candidates were selected for subsequent analysis.

### cDNA display

The DNA libraries (PMI and Binders 1-8), each containing a T7 promoter, were synthesized and subsequently amplified by PCR using 2 × Phanta UniFi Master Mix (Vazyme, Cat: P516) and primers F and R. *In vitro* transcription was performed using the T7 High Yield RNA Synthesis Kit (Yeasen, Cat: 10623ES60) with 1 μg of amplified template DNA at 37 °C for 3 h. Template DNA was removed by adding 2 U of DNase I (NEB, Cat: M0303) and incubating at 37 °C for 15 min. mRNA was purified using VAHTS RNA Clean Beads (Vazyme, Cat: N412). A reverse transcription primer (Primer RT) was conjugated to a puromycin-PEG linker (an optional FAM fluorescent label may be incorporated into the linker to facilitate identification of the target product during PAGE) at a 1:3 molar ratio overnight at room temperature, followed by purification with the Monarch® Spin PCR and DNA Cleanup Kit (NEB, Cat: T1130L). Purified mRNA (2 μg) was annealed with the conjugate at a 1:1 ratio and translated using the PURExpress ΔRF123 system (NEB, Cat: E6850S) at 37 °C for 2 h. Ribosomes were dissociated by adding EDTA to a final concentration of 30 mM and incubating at 37 °C for 5 min, followed by centrifugation (13,000× g, 4 °C, 4 min). The translation product was purified, and cDNA was synthesized from 500 ng of the fusion intermediate using the Hifair^®^ II 1st Strand cDNA Synthesis Kit (Yeasen, Cat: 11121ES60). Enrichment was then performed with anti-FLAG magnetic beads (Yeasen, Cat: 20565ES03) at 0.6 μg per 10 μL for 3 h at room temperature, yielding a library in which FLAG-tag-TEV-binder peptides were expressed and conjugated to the mRNA/cDNA. After washing with 1× TBST, the library was eluted using 5 U of TEV protease (Vazyme, Cat: JE1006-01). Intermediates and eluates were analyzed on 4-8% urea-PAGE gels with FAM fluorescence and GelRed staining (UElandy, Cat: S2009L). The purified library was ligated to nanopore sequencing adapters with the assistance of a splint oligonucleotide using T4 DNA ligase (NEB, Cat: E6056L). The cDNA display library was loaded onto the nanopore flow cell. Nanopore sequencing was initially performed in the absence of the target protein to eliminate potential batch effects. After baseline acquisition, 0.4 μM MDM2 (1-118) was introduced into the same flow cell for incubation and subsequent sensing.

### SPR validation

SPR binding kinetics were measured on an S-CLASS instrument (Polariton Life Sciences, Suzhou, China) using a Sensor Chip SA. Biotinylated ligand (peptide) was captured onto the streptavidin chip surface at a flow rate of 10 μL/min for 60 s. Kinetic assays were performed in a 2× HBS-ET running buffer (pH 7.4) at a flow rate of 30 μL/min, with two-fold serial dilutions of the target (MDM2 (1-118)). Association was monitored for 60 s, followed by dissociation for 1600–1800 s. Sensorgrams were fitted to a 1:1 Langmuir binding model using the instrument’s evaluation software.

### Structural analysis

The complex of MDM2 (1-118) and Binder 5 was predicted using ColabFold v1.6.2 with AlphaFold2-Multimer v3. Five models were generated, and all models were subjected to AMBER relaxation. Model quality was assessed by ipTM, PAE and per-residue pLDDT. For the positive-control PMI-MDM2 complex, the experimentally solved crystal structure was retrieved directly from the PDB (3EQS). MDM2-Binder 5 flexible docking was performed using the HADDOCK2.4 web-server. The relaxed AlphaFold2-Multimer-predicted receptor monomer structure was used as the input receptor. The peptide sequence ETFEEYWALLMS was provided as the ligand. No active residues were predefined for global *ab initio* docking. The entire peptide was set as fully flexible during docking. Top-ranked docking clusters were analyzed for binding interface and intermolecular contacts. Interfacial parameters including BSA, *Δ*_*i*_*G*, and interfacial-residue statistics of both Binder 5-MDM2 and PMI-MDM2 complexes were computed and comparatively analyzed via the PDBePISA web-server. Structural visualization and figure rendering were carried out using PyMOL.

## Data availability

The data that support the findings of this study have been deposited into CNSA^47^ of CNGBdb with accession number CNP0010104.

## Code availability

This project’s source code is hosted on GitHub and released under the BSD 2-Clause License at the link: https://github.com/BGINPS/npspy(v1.2.0).

## Acknowledgements

This work was supported by the Shenzhen Natural Science Foundation JCYJ20260611160737044 and JCYJ20260611161148057. We thank Dr. Xiaojing Sheng, a former group member, for providing recombinant protein ClpS2M1 used in this work.

## Author contributions

Yishuo Zhang and Hailin Pan performed the nanopore experiments, managed data acquisition, and conducted the binding affinity analyses. Yufeng Zhang and Huixian Zeng established the real-time nanopore sensing platform. Beibei He executed the peptide-protein interaction predictions and identified potential binder candidates. Lingxuan Zhang and Habib Muhammad facilitated peptide modification and PEGylation. Shizhe Jiang and Wenzhi Wang facilitated data processing. Dapeng Wang and Tianyu Xue advised on the kinetic analyses and facilitated the SPR validation. Liuxin Shi, Xiao Shi, Xue Wu, Wenfeng Liu, Chuanyu Liu, Ou Wang, Yuliang Dong, and Longqi Liu provided critical insights and contributed to project discussions. Junyi Chen and Ji Wang conceptualized and designed the project, and wrote the manuscript. Xun Xu provided crucial conceptual and technical guidance for the integrated DBTL pipeline and high-throughput affinity screening. Junyi Chen, Xun Xu, and Ji Wang co-supervised the project.

